# PEPPI-AB: A Gel-Based Workflow for Hierarchical Disassembly and Multi-Level Mass Spectrometric Characterization of Antibodies

**DOI:** 10.64898/2026.12.03.770981

**Authors:** Ayako Takemori, Philipp T Kaulich, Takeshi Kawamura, Kazuki Sasaki, Naoyuki Sugiyama, Keiko Masuda, Yoshihiro Shimizu, Andreas Tholey, Nobuaki Takemori

**Affiliations:** Advanced Research Support Center, Ehime University, Ehime, Japan; Systematic Proteome Research & Bioanalytics, Institute for Experimental Medicine, Christian-Albrechts-Universität zu Kiel, Kiel, Germany; Isotope Science Center, The University of Tokyo, Tokyo, Japan; Department of Oncopeptidomics, Tochigi Cancer Center, Tochigi, Japan; Department of Peptidomics, Sasaki Institute, Tokyo, Japan; Omics Research Center, National Cerebral and Cardiovascular Center, Osaka, Japan; Laboratory for Cell-Free Protein Synthesis, RIKEN Center for Biosystems Dynamics Research, Kobe, Japan

**Keywords:** Antibody characterization, SDS-PAGE, Middle-down mass spectrometry, Bottom-up mass spectrometry, Rapid proteolysis

## Abstract

Mass spectrometric characterization of antibodies increasingly relies on integrating complementary information obtained at multiple structural levels. This has created a growing demand for practical workflows that can rapidly generate antibody-derived subunits and fragments for diverse analytical applications. Here, we present PEPPI-AB, a gel-based fractionation workflow that enables the hierarchical isolation and recovery of antibody-derived species for multi-level mass spectrometric characterization. In PEPPI-AB, IgG is enzymatically and chemically processed into fragments and subunits, including F(ab′)₂, single-chain Fc, heavy chain, light chain, and Fd′, which are separated by sodium dodecyl sulfate-polyacrylamide gel electrophoresis and selectively recovered in their intact forms. Repeated cycles of electrophoretic separation and protein recovery enable stepwise disassembly of IgG into structurally defined species. The resulting fractions can be directly subjected to chromatography-free intact-mass and middle-down mass spectrometric analyses. In parallel, these same recovered fractions can be directly subjected to rapid anion-exchange disk-based digestion and peptide purification for bottom-up analysis. This approach reduces enzymatic digestion from overnight to minutes while maintaining analytical reproducibility and providing efficient peptide recovery and extensive sequence coverage. The overall PEPPI-AB workflow was further demonstrated to be applicable to multiple human IgG subclasses and enzymatically processed antibodies. This work extends high-resolution PAGE from a primarily analytical separation method into a preparative platform that connects antibody fractionation with downstream mass spectrometric analysis. By generating structurally defined antibody-derived species that can be directed toward middle-down and bottom-up analyses from a common fractionation workflow, PEPPI-AB provides a flexible measurement platform for antibody structural characterization, proteoform analysis, sequence verification, and future de novo sequencing applications.

**Visual Abstract:** 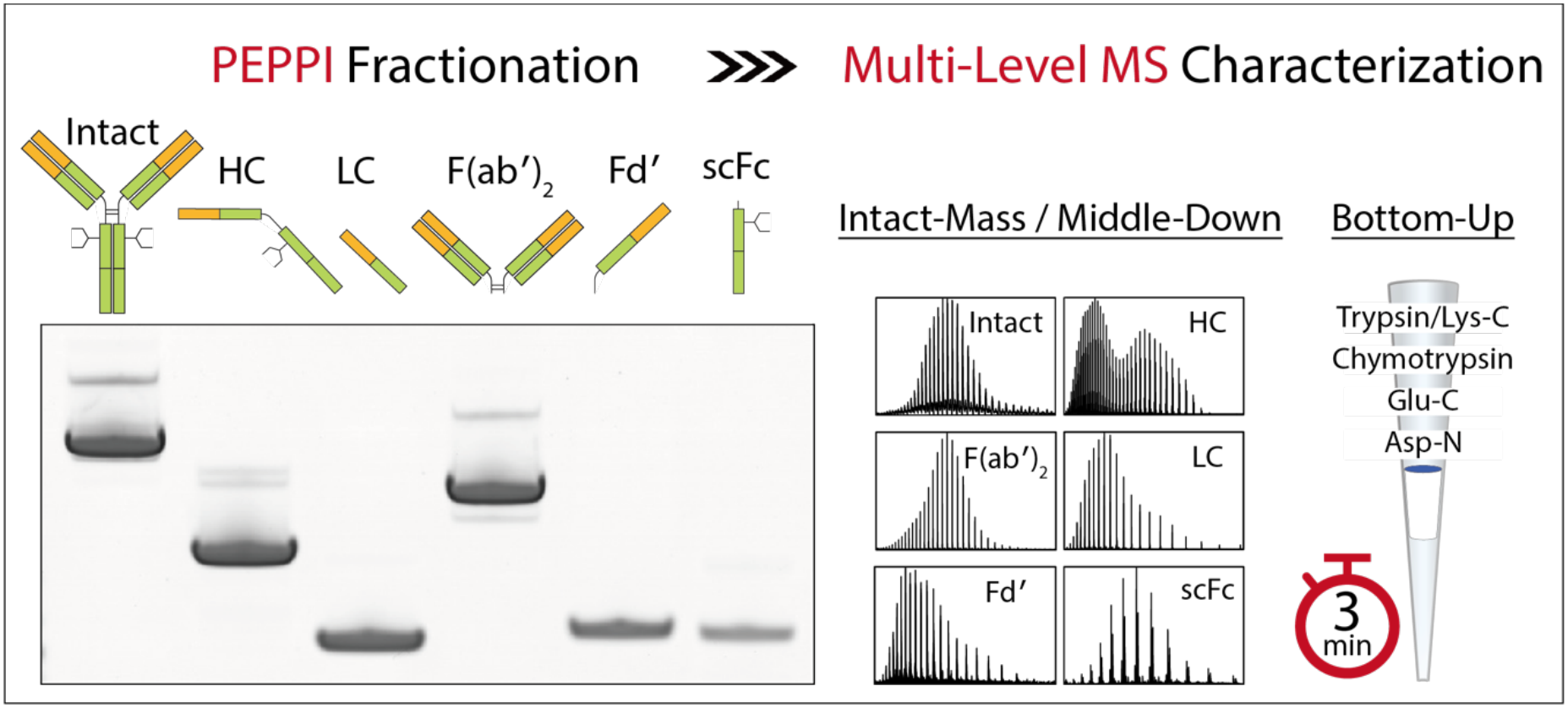

## 1. Introduction

Comprehensive characterization of monoclonal antibodies is important in both antibody research and therapeutic antibody development.^1,2^ Such characterization requires accurate determination and verification of primary sequences together with assessment of structural heterogeneity arising from glycosylation, other post-translational modifications, disulfide-bond architectures, and proteolytic processing.^3,4^ Mass spectrometry (MS) provides complementary information across multiple structural levels through intact-mass, middle-down, and bottom-up analyses.^5^ Intact-mass analysis provides a rapid assessment of overall molecular mass and major sources of heterogeneity at the whole-antibody level, whereas bottom-up MS analysis enables sensitive sequence identification and localization of post-translational modifications.^5,6^ Positioned between these approaches, middle-down MS analysis reduces the analytical complexity of intact antibodies while retaining larger structural units and their associated proteoform information.^7,8^ Integration of these analytical levels therefore provides a basis for comprehensive characterization of antibody sequence and structural heterogeneity.

To fully utilize these advances, the implementation of multi-level MS analyses requires the preparation of structurally defined antibody-derived species suitable for each analytical workflow. Various fragments and subunits can be readily generated through structure-specific enzymatic digestion, such as IdeS digestion,^9–11^ or by reduction of disulfide bonds.^5^ However, the resulting species are typically present as complex mixtures, rendering the isolation and recovery of individual species in a highly purified form difficult. This challenge is particularly relevant to middle-down MS analysis, where the quality of mass spectrometric characterization depends strongly on the efficient separation and recovery of target species.^5,7^ Although liquid chromatography (LC) and other fractionation methods have been employed for the isolation of antibody-derived fragments and subunits, the simultaneous preparation of multiple species often requires laborious workflows and extensive sample handling. Furthermore, because different analytical levels frequently rely on distinct sample preparation procedures, multi-level MS characterization can be associated with increased workflow complexity, sample loss, and difficulties in correlating information across analytical platforms. Therefore, there remained a need for a versatile sample preparation platform that enables efficient separation and recovery of multiple antibody-derived species generated through hierarchical disassembly, while also facilitating their subsequent application to both middle-down and bottom-up MS analyses.

Sodium dodecyl sulfate-polyacrylamide gel electrophoresis (SDS-PAGE) is a simple, robust, and widely accessible method for separating proteins according to their molecular size and has long been used for the analysis of proteins and protein complexes.^12^ In antibody research, SDS-PAGE is also routinely used to assess intact antibodies and antibody-derived species generated by enzymatic cleavage or reduction. Despite its excellent resolving capability and widespread availability, however, the use of SDS-PAGE as a preparative separation method has been limited by the challenges associated with recovering intact proteins from polyacrylamide gels for subsequent analyses. To overcome this general limitation of gel-based protein separation, we previously developed PEPPI (<u>P</u>assively <u>E</u>luting <u>P</u>roteins from <u>P</u>olyacrylamide gels as Intact species), a method for the efficient recovery of PAGE-separated proteins in their intact form.^13,14^ PEPPI enables the rapid extraction of Coomassie Brilliant Blue (CBB)-stained proteins from gels while preserving their intact molecular state, thereby allowing the recovered proteins to be directly subjected to downstream MS analyses. To date, PEPPI has primarily been utilized as a protein fractionation and recovery strategy for top-down and middle-down proteomics, providing an effective means of transferring PAGE-separated proteins to structural MS workflows.^15–20^ We further developed AnExSP (<u>An</u>ion <u>Ex</u>change disk-assisted <u>S</u>equential sample <u>P</u>reparation), a rapid enzymatic digestion method for PAGE-recovered proteins.^21,22^ AnExSP enables sequential protein capture, washing, and enzymatic digestion on an anion-exchange membrane disk, facilitating efficient peptide preparation from limited amounts of protein within a short processing time. Thus, proteins recovered by PEPPI can be utilized not only for intact-mass and middle-down MS analyses but also for rapid bottom-up characterization when coupled with AnExSP. Together, these characteristics suggested that PAGE separation, PEPPI recovery, and AnExSP digestion could provide a versatile basis for integrating multiple levels of MS analysis of antibody-derived species.

Here, we have developed PEPPI-AB (PEPPI for Antibody analysis), an integrated workflow that combines the isolation of antibody fragments and subunits with multi-level MS characterization by leveraging the complementary capabilities of PEPPI and AnExSP. In this workflow, antibody-derived species generated through IdeS digestion and reductive cleavage are separated by SDS-PAGE and subsequently recovered by PEPPI, enabling the preparation of samples suitable for MS analysis. The recovered fractions can then be directly subjected to intact mass measurements and middle-down MS analyses. Through rapid enzymatic digestion using AnExSP, these fractions can also be utilized in bottom-up MS characterization. Using a reference IgG1 antibody, we established and evaluated the PEPPI-AB workflow for the isolation and recovery of multiple antibody-derived species, including heavy chain (HC), light chain (LC), F(ab′)₂, Fd′, and single-chain Fc (scFc). We further assessed its applicability using an independent reference antibody as well as representative human IgG subclasses. Collectively, these results demonstrate that PEPPI-AB provides a practical sample preparation platform for linking intact-mass, middle-down, and bottom-up MS analyses through the efficient recovery of antibody-derived species generated by hierarchical antibody disassembly.

## 2. Experimental Section

### 2.1 Materials

AIST-MAB (humanized IgG1κ monoclonal antibody solution, NMIJ CRM 6208-B, 5 g/L), sequencing-grade Lys-C, and WIDE-VIEW Prestained Protein Size Marker III were purchased from FUJIFILM Wako (Osaka, Japan). Agilent-NISTmAb (humanized IgG1κ monoclonal antibody; 5191-5744) was purchased from Agilent Technologies (Santa Clara, CA, USA). Recombinant human IgG2κ (HCA193), IgG3κ (HCA194), and IgG4κ (HCA195) antibodies were purchased from Bio-Rad Laboratories (Hercules, CA, USA). IdeS (FabRICATOR; A0-FR1-008) was purchased from Genovis AB (Lund, Sweden).

Recombinant PNGase F, Trypsin/Lys-C Mix, sequencing-grade chymotrypsin, sequencing-grade Glu-C, and sequencing-grade Asp-N were purchased from Promega Corporation (Madison, WI, USA). NuPAGE 4–12% Bis-Tris precast gels (10 wells, 1 mm thickness), MES Running Buffer, and 4 × LDS Sample Buffer were purchased from Thermo Fisher Scientific (Waltham, MA, USA). EzStain AQua CBB was purchased from ATTO Corporation (Tokyo, Japan). Sera-Mag SpeedBead carboxylate-modified E3 and E7 magnetic particles were purchased from Cytiva (Marlborough, MA, USA). Empore SPE disks (anion-exchange disks for anion-exchange StageTips and polystyrene-divinylbenzene (SDB-XC) disks for SDB StageTips) were purchased from CDS Analytical (Oxford, PA, USA). Dithiothreitol (DTT), iodoacetamide, methanol, chloroform, acetonitrile, ammonium bicarbonate (ABC), formic acid, trifluoroacetic acid, and other reagents were of analytical grade.

### 2.2 Establishment of the PEPPI-AB Workflow

The PEPPI-AB workflow was established and optimized using AIST-MAB. HC, LC, F(ab′)₂, scFc, and Fd′ were generated through combinations of enzymatic and chemical treatments and isolated as individual fractions by SDS-PAGE and PEPPI recovery.

#### 2.2.1 Isolation of Intact IgG, HC, and LC

For isolation of intact IgG, 50 μL of AIST-MAB was mixed with 25 μL of 4 × LDS sample buffer and 25 μL of ultrapure water. For isolation of HC and LC, 50 μL of AIST-MAB was mixed with 25 μL of 4 × LDS sample buffer, 21 μL of ultrapure water, and 2 μL of 250 mM DTT. The sample was incubated at 37 °C for 1 h, followed by alkylation with 2 μL of 1 M iodoacetamide for 30 min at room temperature in the dark. Samples were separated using NuPAGE 4–12% Bis-Tris gels with MES running buffer at a constant voltage of 180 V for 30 min. After electrophoresis, gels were stained with EzStain AQua for 3 min and washed with water for 3 min. Bands corresponding to intact IgG, HC, and LC were excised, and the proteins were recovered from the gel using the PEPPI procedure.^14^ Recovered proteins were purified by methanol-chloroform-water (MCW) precipitation.

#### 2.2.2 Isolation of F(ab′)₂ and scFc

For preparation of F(ab′)₂ and scFc, 25 μL of AIST-MAB was mixed with 5 μL of IdeS solution (1 U/μL) and incubated at 37 °C for 4 h. Following digestion, 7 μL of ultrapure water and 13 μL of 4 × LDS sample buffer were added. Samples were subjected to SDS-PAGE under the same conditions described above. Bands corresponding to F(ab′)₂ and scFc were excised, and in-gel fragments were recovered using PEPPI. Recovered F(ab′)₂ fractions were purified by MCW. For purification of scFc, previously described single-pot solid-phase-enhanced sample preparation (SP3) and AnExSP procedures were applied.^23^ In brief, proteins were captured on SP3 beads prepared from Sera-Mag SpeedBead E3 and E7 magnetic particles, washed with 80 % (v/v) methanol and acetonitrile, and re-eluted in 0.05% (w/v) SDS containing 100 mM ABC. Samples were subsequently subjected to AnExSP purification.

#### 2.2.3 Isolation of Fd′

For isolation of Fd′, the PEPPI-recovered F(ab′)₂ fraction obtained as described in Section 2.2.2 was used. An aliquot (100 μL) of the recovered solution was mixed with 400 μL of acetonitrile and centrifuged at 15,000 × g for 5 min. The resulting pellet was dissolved in 20 μL of 1 × LDS sample buffer. The recovered F(ab′)₂ was reduced by adding 1 μL of 250 mM DTT and incubating at 37 °C for 1 h. Subsequently, 1 μL of 1 M iodoacetamide was added, and alkylation was performed at room temperature for 30 min in the dark. After addition of 18 μL of 1× LDS sample buffer, the sample was subjected to a second SDS-PAGE under the same conditions described above. The Fd′ band was excised and recovered using PEPPI. The recovered Fd′ was purified using the same SP3 and AnExSP workflow described for scFc.

### 2.3 Intact-Mass and Middle-Down MS Analysis

The purified samples were resuspended in 3 µl cooled (−20 °C) 80% (v/v) formic acid, vortexed, and incubated for 5 min at −20 °C.^24^ After adding 27 µl Milli-Q water (4 °C), the samples were further diluted to 1:1 with 80% (v/v) acetonitrile, 0.04% (v/v) formic acid. The solution was centrifuged (21,100 rcf, 4 °C, 5 min) and transferred to LC vial inserts.

The intact-mass and middle-down MS analyses were performed with a flow-based direct-infusion setup using a Vanquish Neo LC (Thermo Fisher Scientific) coupled online to an Orbitrap Eclipse Tribrid mass spectrometer (Thermo Fisher Scientific). The pre-column was replaced by a 20 µL sample loop, and the analytical column was replaced by a bare fused silica capillary (20 µm × 35 cm). Samples were analyzed by injecting 0.5 µl for MS1-only and 1 µL for MS/MS measurements and an isocratic flow of 40% (v/v) acetonitrile and 0.045% (v/v) formic acid was applied. In the first minute, a flow rate of 300 nL/min was applied, which was then reduced to 150 nL/min for 6 min. After each sample, the sample loop and capillary were washed to prevent carryover.

MS1 spectra were acquired in medium- (i.e., non-isotopically resolved) or high-resolution (i.e., isotopically resolved) mode in the Orbitrap in the “protein mode”, with an AGC target of 1,000%, a source-induced dissociation voltage of 15 V, and an RF lens of 30%. Medium-resolution spectra were acquired at a resolution of 7,500, with a maximum injection time of 50 ms and 16 microscans. High-resolution spectra were acquired at a resolution of 240,000, with a maximum injection time of 502 ms and 8 microscans.

For targeted MS2 analysis, different precursor charge states were isolated in the quadrupole using an isolation window of 2 *m/z*. MS2 spectra were acquired at a resolution of 240,000, with a maximum injection time of 502 ms, a scan range of 200–2000 *m/z*, an AGC target of 2,000%, and four microscans. Fragmentation was performed using higher-energy collisional dissociation (HCD) at normalized collision energies of 20%, 30%, and 40%, and electron-transfer/higher-energy collision dissociation (EThcD) using 5 ms ETD reaction time in combination with supplemental activation energies of 12%, 18%, or 25%, and 3 ms ETD reaction with 18% HCD.

### 2.4. Intact-Mass and Middle-Down Data Analysis

Non-isotopically resolved MS1 spectra were deconvolved using UniDec (default settings, except for data processing parameter “Bin Every”: 2 and UniDec parameter “Sample Mass Every (Da)”: 0.1),^25^ and the average masses have been reported. Isotopically resolved MS1 spectra were processed using Xtract within Freestyle (v.1.8SP1, Thermo Fisher Scientific) with default settings, and monoisotopic masses have been reported.

For MS2 data analysis, individual spectra were deconvolved using FLASHDeconv^26^ with default settings. Only fragment masses with a q-score above 0.5 were retained, and deconvolved fragment masses obtained across different ion activation methods were combined. Fragment maps were generated using ProSight Lite^27^ with a fragment mass tolerance of ±5 ppm.

All intact-mass/middle-down MS data have been uploaded to the ProteomeXchange Consortium via the PRIDE partner repository^28^ with the accession PXD088096.

### 2.5 AnExSP Digestion

Enzymatic digestion of PEPPI-isolated F(ab′)₂ for bottom-up MS analysis was performed using a modified version of the previously reported workflow.^21^ PEPPI-isolated F(ab′)₂ (0.3 μg/μL in 0.05% (w/v) SDS/100 mM ABC; 20 μL) were reduced by adding 1 μL of 250 mM DTT and incubating at 37 °C for 1 h. Subsequently, 1 μL of 1 M iodoacetamide was added, and alkylation was performed at room temperature for 30 min in the dark. An aliquot (7.1 μL, approximately 2 μg of F(ab′)₂) of the reduced and alkylated sample was loaded onto each anion-exchange StageTip, washed with 100 mM ABC, and subjected to on-disk proteolysis. Trypsin/Lys-C Mix, Lys-C, chymotrypsin, Glu-C, and Asp-N were evaluated at a fixed enzyme-to-substrate ratio of 1:10 (w/w). For Trypsin/Lys-C Mix and Lys-C, digestion times of 1, 3, 10, and 30 min were compared, whereas chymotrypsin, Glu-C, and Asp-N digestions were performed for 3 min under otherwise identical conditions. Following digestion, peptides were recovered using 0.5% (v/v) formic acid in 30% (v/v) acetonitrile and dried in a centrifugal evaporator. For comparison, conventional overnight digestion was performed as follows: A 7.1 μL aliquot of the reduced and alkylated sample was diluted with 33 μL of water, followed by the addition of 150 μL of ethanol and 10 μL of SP3 bead suspension. The mixture was agitated at 1,200 rpm for 10 min, after which the beads were collected using a magnetic separator. The beads were washed twice with 400 μL of 80% (v/v) ethanol and once with 400 μL of acetonitrile and then resuspended in 40 μL of 100 mM ABC. Trypsin/Lys-C Mix was added at an enzyme-to-substrate ratio of 1:50 (w/w), whereas chymotrypsin, Glu-C, and Asp-N were added at a ratio of 1:100 (w/w). Samples were incubated at 37 °C for 16 h with agitation at 300 rpm. Following digestion, the samples were acidified by adding 10 μL of 5% (v/v) trifluoroacetic acid, desalted using SDB StageTips, and dried in a centrifugal evaporator. Peptide samples obtained by both AnExSP and SP3 were each reconstituted in 11 μL of 0.1% formic acid. A 1 μL aliquot of each was used for MALDI-TOF MS analysis to assess the peptide profiles and the remaining samples were subjected to LC-MS/MS analysis.

MALDI-TOF MS analysis was performed using an AXIMA MALDI-TOF/TOF mass spectrometer (Shimadzu, Kyoto, Japan) in positive-ion reflectron mode with α-cyano-4-hydroxycinnamic acid (CHCA) as the matrix. Observed peptide signals were manually compared with theoretical peptide masses generated using MS-Digest in Protein Prospector (University of California, San Francisco; https://prospector.ucsf.edu/).

### 2.6 Bottom-Up MS Analysis

The digestion-time optimization experiments shown in **Figure 4C** were analyzed using an UltiMate 3000 nanoLC system (Thermo Fisher Scientific) coupled to a Q Exactive Orbitrap mass spectrometer equipped with a Nanospray Flex ion source (Thermo Fisher Scientific). A 1 μL aliquot of each peptide solution was injected for nanoLC-MS/MS analysis. Peptides were concentrated on an Acclaim PepMap 100 C18 trap column (0.075 × 20 mm, 3 μm; Thermo Fisher Scientific) and separated on a nanocapillary C18 analytical column (0.075 × 150 mm, 3 μm; Nikkyo Technos, Tokyo, Japan) at a flow rate of 200 nL/min. Mobile phase A consisted of 0.1% (v/v) formic acid in ultrapure water, and mobile phase B consisted of 0.1% (v/v) formic acid in acetonitrile. Peptides were separated using the following gradient: 5% B for 5 min, 5– 40% B over 75 min, 40–90% B over 1 min, and 90% B for 4 min. Full MS spectra were acquired over an *m/z* range of 310–2000 at a resolution of 70,000. The ten most intense multiply charged precursor ions with charge states of 2–4 were selected for fragmentation. MS/MS spectra were acquired in the Orbitrap at a resolution of 15,000 using HCD fragmentation at a normalized collision energy of 30. Dynamic exclusion was set to 30 s, and the precursor intensity threshold was set to 1.6 × 10⁵.

Comparative analyses of the AnExSP and SP3 workflows, multiprotease digestion experiments, and sequence coverage analyses shown in **Figures 4D and 4E** were performed using an Advance UHPLC system (Bruker Daltonics, Bremen, Germany) equipped with an HTS PAL autosampler (CTC Analytics, Zwingen, Switzerland) and coupled to an Orbitrap Fusion mass spectrometer equipped with a nano-electrospray ionization source (Thermo Fisher Scientific). A 1 μL aliquot of each peptide solution was injected for nanoLC-MS/MS analysis. Peptides were separated on a reverse-phase column (L-column 3 0.2 × 150 mm, 3 μm; CERI, Japan) at a flow rate of 1 μL/min. Mobile phase A consisted of 0.1% (v/v) formic acid in ultrapure water, and mobile phase B consisted of 100% acetonitrile. Peptides were separated using the following gradient: 5–30% B over 75 min, 30–95% B over 1 min, and 95% B for 4 min. The Orbitrap Fusion was operated in positive-ion DDA mode. Full MS spectra were acquired over an m/z range of 310–1500 at a resolution of 60,000. The most intense precursor ions with charge states of 2– 6 were selected for fragmentation in data-dependent acquisition (DDA) mode with a cycle time of 2 s. MS/MS spectra were acquired in the Orbitrap at a resolution of 30,000 using HCD with stepped normalized collision energies of 15, 30, and 45. The precursor intensity threshold was set to 5.0 × 10⁵.

DDA data acquired using the Orbitrap Fusion were analyzed using PEAKS Studio version 13.5 (Bioinformatics Solutions Inc., Waterloo, ON, Canada). MS/MS spectra were searched against the Swiss-Prot human protein sequence database (20,421 entries; UniProt release 2025), supplemented with sequences for the AIST-MAB Fd′ fragment and light chain, two AIST-MAB heavy-chain variants with or without the C-terminal Lys residue, mature IdeS lacking the signal peptide, bovine chymotrypsin chains A–C, trypsin, Lys-C, Asp-N, Glu-C, PNGase F, and Benzonase Nuclease. Database searches were performed using the corresponding enzyme specificity, allowing up to three missed cleavages. Precursor and fragment mass tolerances were set to 10 ppm and 25 mmu, respectively. Carbamidomethylation of Cys was specified as a fixed modification, whereas protein N-terminal acetylation, conversion of N-terminal Gln to pyro-Glu, C-terminal Lys loss, and oxidation of Met were specified as variable modifications, with a maximum of two variable modifications allowed per peptide. A decoy database search was enabled, and peptide identifications were filtered at a false discovery rate (FDR) of <1%. Peptide peak areas obtained from PEAKS Studio were used for quantitative comparison of the Trypsin/Lys-C digests.

The DDA data have been deposited to the ProteomeXchange Consortium via the jPOST partner repository^29^ with the dataset identifier PXD088201 (jPOST ID: JPST005139).

### 2.7 PNGase F Treatment and Isolation of Deglycosylated HC

AIST-MAB (20 μL) was incubated with 2 μL of PNGase F solution (10 U/μL) at 37 °C for 16 h. A control sample without PNGase F was processed in parallel. An aliquot (10 μL) of each reaction mixture was mixed with 2 μL of 250 mM DTT and incubated at 37 °C for 1 h. Subsequently, 2 μL of 1 M iodoacetamide was added, and alkylation was performed for 30 min at room temperature in the dark. After addition of 4.6 μL of 4 × LDS sample buffer, the samples were heated at 70 °C for 1 min. The samples were separated on NuPAGE 4–12% Bis-Tris gels under the electrophoretic conditions described above. The PEPPI-recovered HC was captured on SP3 beads and subsequently recovered in 10 μL of 1 × LDS sample buffer for reanalysis by SDS-PAGE. For peptide-level evaluation of deglycosylation, PEPPI-recovered HC was subjected to Trypsin/Lys-C digestion for 3 min using AnExSP. The resulting peptides were analyzed using a neofleX MALDI-TOF/TOF mass spectrometer (Bruker Daltonics,Bremen, Germany) in positive-ion reflector mode with CHCA as the matrix. The peptide containing the N-glycosylation site was further analyzed by MALDI-MS/MS. Fragment ions were manually assigned by comparison with theoretical b- and y-type fragment ions calculated using MS-Product in Protein Prospector.

## 3. Results and Discussion

### 3.1 Hierarchical Disassembly and Isolation of Antibody-Derived Species by PEPPI-AB

To enable multi-level mass spectrometric characterization of antibodies, we designed the PEPPI-AB workflow (**Fig. 1A**). The central concept of PEPPI-AB is to isolate structurally defined antibody species representing different levels of molecular organization through iterative cycles of molecular disassembly, SDS-PAGE separation, and PEPPI recovery. By repeating these operations when required, progressively smaller and more structurally defined species can be obtained from the same antibody molecule and individually subjected to downstream analyses.

**Figure 1.**
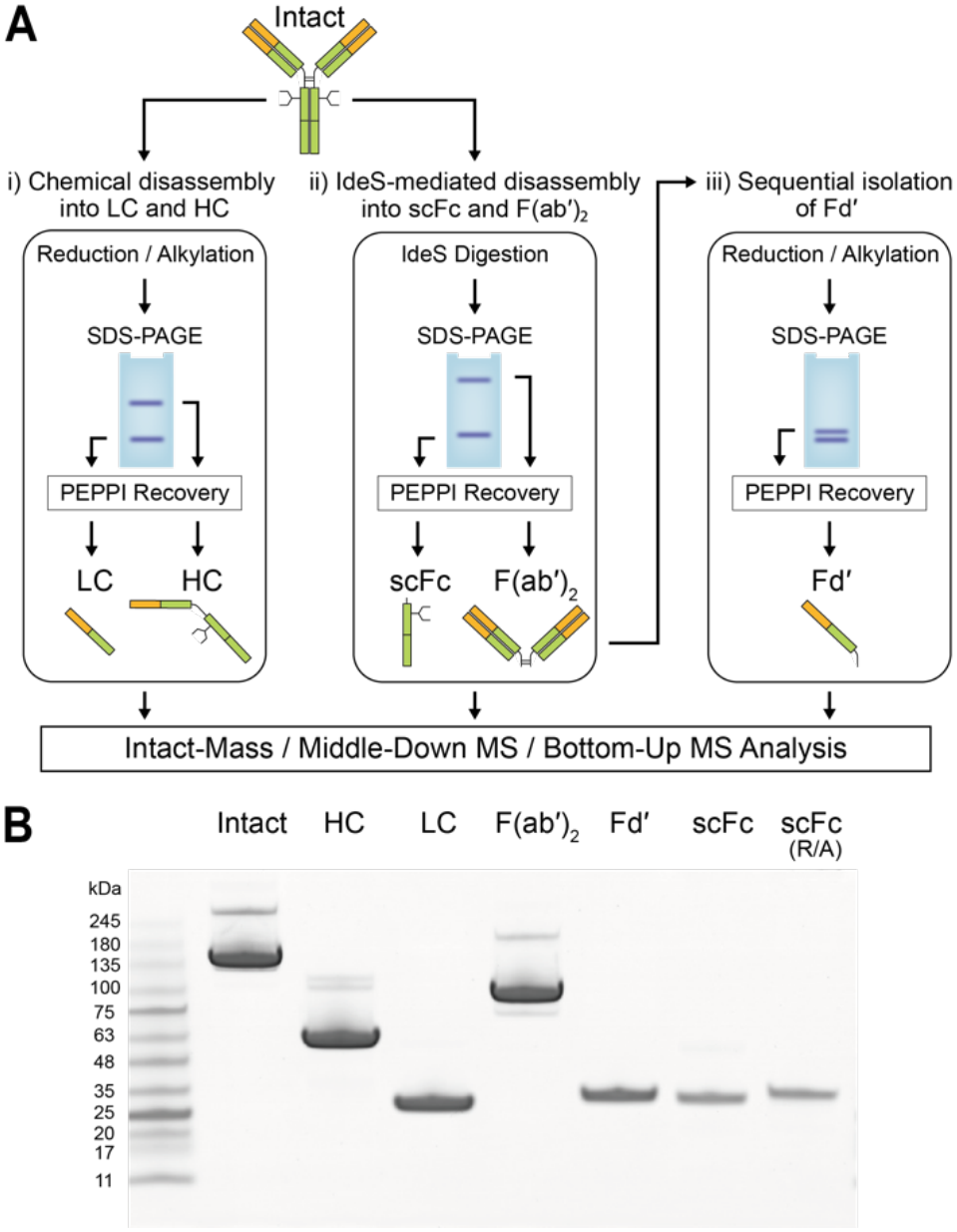
Hierarchical disassembly and isolation of antibody-derived species by PEPPI-AB. (A) Schematic representation of the PEPPI-AB workflow. Antibody-derived species were isolated through three complementary fractionation routes: (i) reductive disassembly into heavy chain (HC) and light chain (LC), (ii) IdeS-mediated disassembly into F(ab′)₂ and single-chain Fc (scFc), and (iii) sequential isolation of Fd′ from PEPPI-recovered F(ab′)₂. In each route, target species were separated by SDS-PAGE and selectively recovered by PEPPI. Iterative cycles of molecular processing, PAGE separation, and PEPPI recovery enabled hierarchical isolation of structurally defined antibody-derived species. (B) Representative SDS-PAGE image of antibody-derived fractions isolated by PEPPI-AB. Fractions corresponding to intact IgG, HC, LC, F(ab′)₂, Fd′, and scFc were separated by SDS-PAGE and visualized by CBB staining. An additional scFc fraction subjected to reduction and alkylation [scFc (R/A)] is also shown.

To achieve hierarchical antibody disassembly, enzymatic and chemical treatments were combined. IdeS digestion generated scFC and F(ab′)₂ representing domain-level fragments. In parallel, reduction and alkylation of intact antibodies produced LC and HC, representing chain-level subunits. Furthermore, reduction and alkylation of F(ab′)₂ enabled further disassembly into Fd′ and LC species. Collectively, this strategy extended the analytical scope from intact antibodies to domain-level fragments and chain-level subunits.

To demonstrate hierarchical antibody disassembly by PEPPI-AB, the workflow was first applied to the IgG1 reference material AIST-MAB.^30^ Intact antibodies, IdeS digestion products, and reduced and alkylated antibodies were separated by SDS-PAGE (**Fig. S1A–S1C**). Owing to the relatively high abundance of the samples, target bands were rapidly visualized by aqueous CBB staining for 3 min followed by washing with water for 3 min. Distinct bands corresponding to the target species were excised and individually recovered by PEPPI. Fractions corresponding to intact IgG, LC, HC, scFc, and F(ab′)₂ were successfully isolated from their respective gel bands. To further extend the PEPPI-AB workflow, the recovered F(ab′)₂ was reduced and alkylated and subjected to a second SDS-PAGE separation followed by PEPPI recovery (**Fig. S1D**). Under these conditions, Fd′ and LC were resolved despite their similar molecular masses (**Fig. S1E**), allowing selective isolation of the Fd′ fraction (**Fig. S1F**). Because LC was already obtained directly from reduced and alkylated intact IgG, this second-stage separation was primarily used to isolate Fd′. Through this workflow, a panel of structurally defined antibody-derived species was obtained (**Fig. 1B**). The major workflow steps included reduction and alkylation (1.5 h), IdeS digestion (0.5–4 h), SDS-PAGE (30–40 min), rapid CBB staining and washing (approximately 10 min), and PEPPI recovery (approximately 20 min).

The use of PAGE as a preparative separation method is particularly advantageous for antibody-derived species with similar molecular masses and physicochemical properties. In conventional middle-down workflows, LC, Fd′, and scFc fractions of approximately 23–25 kDa generated by IdeS digestion and reduction are commonly resolved by reversed-phase LC before MS analysis.^5^ In PEPPI-AB, the target species can instead be visualized directly by SDS-PAGE and selectively recovered from the corresponding bands. The sequential isolation of F(ab′)₂ followed by its further disassembly and a second PAGE/PEPPI cycle illustrates how repeated separation and recovery can progressively generate structurally defined species from higher-order antibody fragments.

### 3.2 Direct-Infusion MS Characterization of PEPPI-Isolated Antibody-Derived Species

Because the target species had already been isolated by SDS-PAGE and selectively recovered by PEPPI, the purified fractions could be analyzed without an additional chromatographic separation step. We therefore employed a column-free, flow-based direct-infusion MS setup, in which samples were introduced into the mass spectrometer under isocratic conditions, with a total acquisition time of approximately 7 min per run.

Using this direct-infusion setup, we analyzed the intact IgG, F(ab′)₂, HC, LC, Fd′, and scFc fractions isolated by PEPPI-AB. MS1 spectra corresponding to the expected antibody-derived species were obtained for all fractions (**Fig. 2 and S2**). The F(ab′)₂ fraction yielded one major species with a deconvolved average mass of 97,628.5 Da. For LC and Fd′, isotopically-resolved data yielded monoisotopic masses of 23,713.6 Da and 25,766.6 Da, respectively, in close agreement with their theoretical masses. For scFc, high-resolution MS1 analysis resolved multiple proteoforms corresponding to the major G0, G0F, G1, G1F, G2, and G2F glycoforms. Multiple glycoforms were similarly detected for HC, with deconvolved masses closely matching their theoretical values (**Table S1**). The expected antibody-derived species dominated all fractions (**Fig. S2**), with additional low-abundance species potentially attributable to oxidation. HC remained partially reduced, retaining one disulfide bond, consistent with its reported high stability.^31^ Analysis of intact IgG further revealed a series of molecular species consistent with different combinations of Fc glycoforms, indicating that glycoform heterogeneity could be observed at both the fragment and intact-antibody levels.

**Figure 2.**
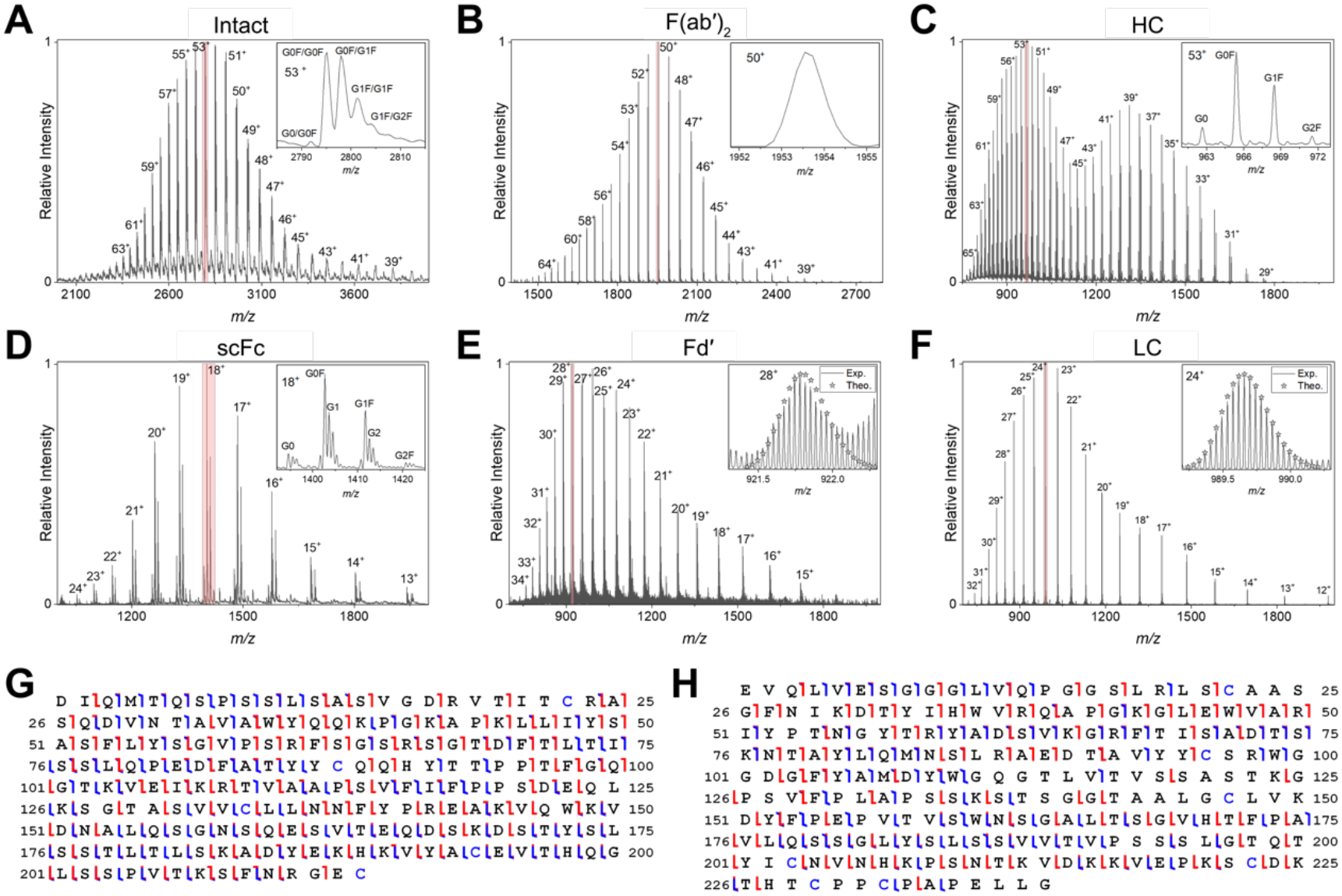
Intact-mass and middle-down MS analyses by direct-infusion MS. After purification, the samples were analyzed by direct-infusion MS. (A–F) MS1 spectra summed across the 7 min acquisition of (A) intact IgG, (B) F(ab′)_2_, (C) HC, (D) scFc, (E) Fd′, and (F) LC. (A–D) were acquired with medium resolution (i.e., non-isotopically resolved), and (E,F) with high resolution (i.e., isotopically resolved). The red box indicates the region enlarged in the inset, where glycoforms are labeled when present. (G,H) LC and Fd′ were analyzed by targeted MS/MS using HCD and EThcD at different normalized collision energies and ETD reaction times. Shown are the fragment maps generated by combining all deconvolved fragment masses obtained across the different fragmentation conditions, using a fragment mass tolerance of 5 ppm for (G) LC (sequence coverage: 89%, p-score: 1.2 × 10^-171^) and (H) Fd′ (sequence coverage: 70%, p-score: 6.1 × 10^-78^).

The suitability of the isolated fractions for middle-down sequencing was further evaluated by direct-infusion MS/MS. Fragment ions generated by HCD and EThcD were combined for sequence assignment, yielding sequence coverages of 89% for LC and 70% for Fd′ (**Fig. 2G,2H**). Glycoform-selective MS/MS of scFc yielded 29% sequence coverage for both the G0F and G1F proteoforms (**Fig. 3**).

**Figure 3.**
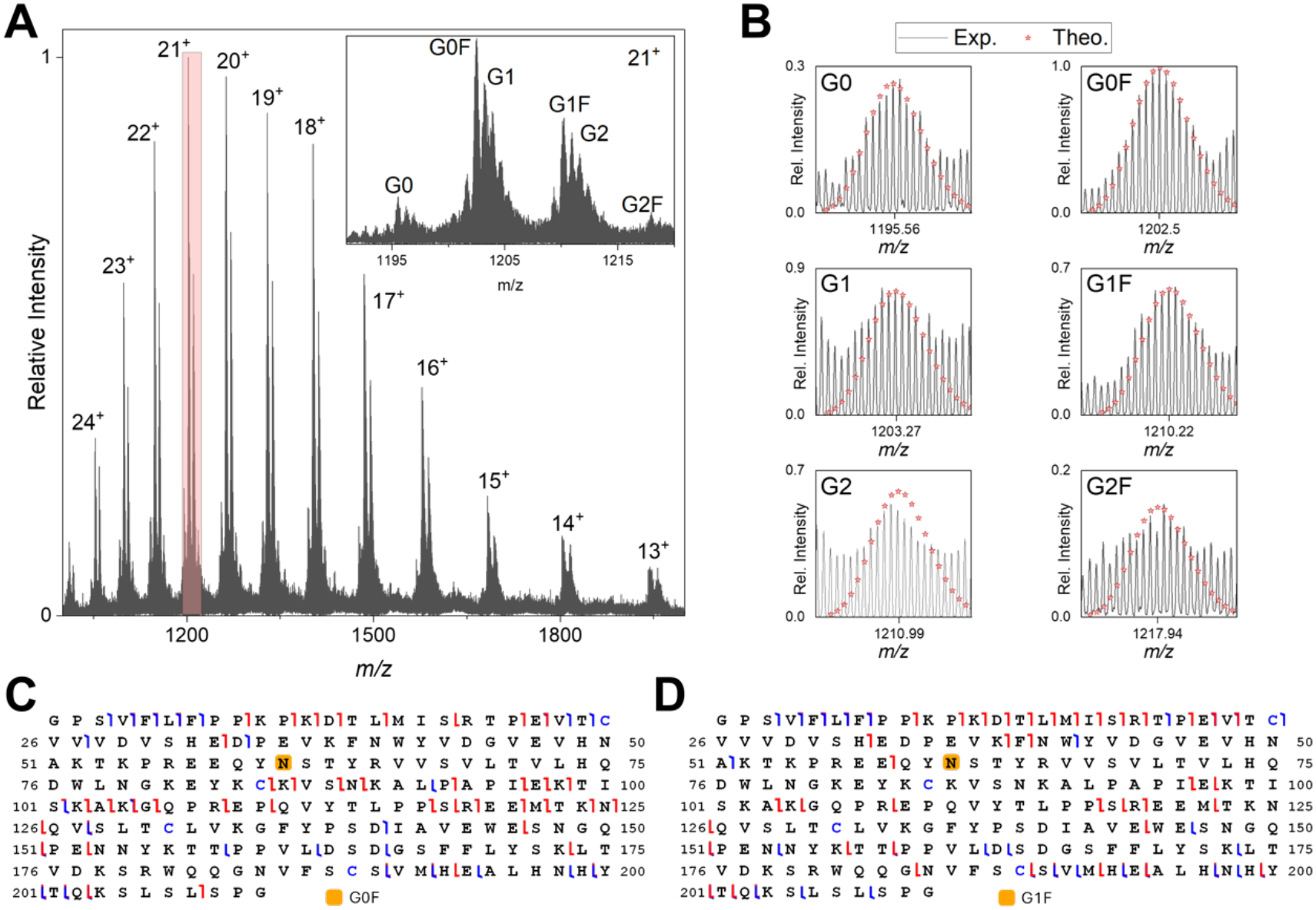
Middle-down MS analysis of the scFc proteoforms. (A) High-resolution, isotopically resolved MS1 spectrum summed across the 7 min acquisition. The red box indicates the region enlarged in the inset, where glycoforms are labeled. (B) Selected glycoforms and their corresponding theoretical isotopic patterns (zoomed-in regions). (C,D) The glycoforms G0F and G1F were analyzed by targeted MS/MS using HCD and EThcD at different normalized collision energies and ETD reaction times. Shown are the fragment maps generated by combining all deconvolved fragment masses obtained across the different fragmentation conditions, using a fragment mass tolerance of 5 ppm for (C) G0F (sequence coverage: 29%, p-score: 5.5 × 10^-16^) and (D) G1F (sequence coverage: 29%, p-score: 9.5 × 10^-6^).

These results show that prior PAGE fractionation reduces sample complexity and enables isolated antibody fractions to be characterized by direct-infusion MS without an additional chromatographic separation step. When PAGE provides sufficient resolution, this approach avoids column use and reduces the potential for chromatographic carryover, while LC-MS remains available when additional selectivity is required. For example, when Fd′ and LC cannot be adequately resolved by PAGE, the isolated F(ab′)₂ can instead be reduced and subjected to LC-MS separation. Prior isolation of F(ab′)₂ remains advantageous because it restricts subsequent analysis to F(ab′)₂-derived species while removing unrelated components of the IdeS reaction mixture. Thus, PEPPI-AB complements rather than replaces conventional LC-MS workflows, providing flexibility in the choice of downstream MS analysis according to the separation achieved by PAGE.

The high sequence coverages obtained for LC and Fd′ further demonstrate that gel-based isolation and PEPPI recovery preserve antibody fractions in a form suitable for middle-down sequence characterization. This is particularly relevant for LC and Fd′ because both contain variable regions and therefore provide sequence information directly relevant to antibody identity and structural heterogeneity.

### 3.3 Rapid Bottom-Up MS Characterization of PEPPI-Isolated Antibody-Derived Species

Antibody-derived species isolated by PEPPI-AB can be subjected not only to middle-down characterization but also to peptide-level analysis. To establish a rapid route from PAGE-separated species to bottom-up MS, we applied AnExSP digestion to the PEPPI-recovered fractions (**Fig. 4A**). In this study, the recovered F(ab′)₂ was used as a model substrate. The PEPPI extract was directly loaded onto an anion-exchange StageTip, where protein adsorption, washing, enzymatic digestion, and peptide recovery were performed sequentially on a single device (**Fig. 4B**). This workflow enabled the removal of residual SDS and CBB-derived contaminants together with enzymatic digestion, minimizing additional sample handling.

**Figure 4.**
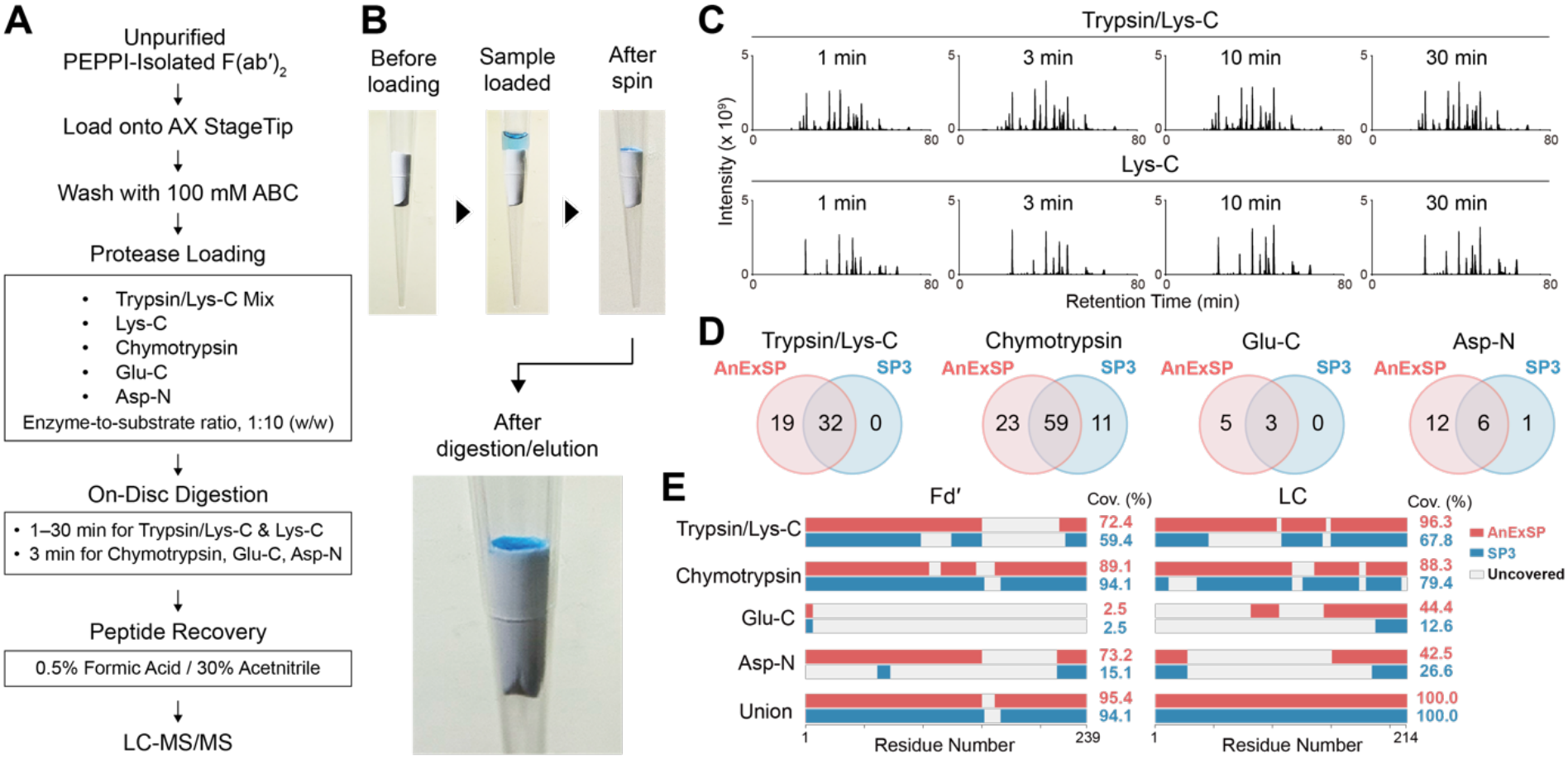
Bottom-up MS characterization of PEPPI-isolated F(ab′)₂ using AnExSP. (A) Experimental workflow for rapid sample preparation of PEPPI-isolated F(ab′)₂ using AnExSP. Unpurified PEPPI fractions were directly loaded onto anion-exchange (AX) StageTips, washed, and subjected to on-disk digestion with five different proteases at an enzyme-to-substrate ratio of 1:10 (w/w). Digestion times from 1 to 30 min were evaluated for Trypsin/Lys-C and Lys-C, whereas chymotrypsin, Glu-C, and Asp-N were evaluated using a 3-min digestion. (B) Representative photographs illustrating AnExSP processing of PEPPI-isolated F(ab′)₂. From left to right, the images show a StageTip assembled by packing an Empore anion-exchange disk into a 200 μL disposable pipette tip, loading of the CBB-containing PEPPI fraction, retention of CBB-containing material on the disk after centrifugation, and an enlarged view of the disk after digestion and peptide elution, showing residual CBB retained on the disk. (C) Base peak chromatograms obtained by LC-MS analysis of F(ab′)₂ digests following Trypsin/Lys-C or Lys-C digestion for 1, 3, 10, and 30 min. (D) Comparison of detected peptide identifications obtained by 3-min AnExSP digestion and SP3-based overnight digestion (16 h) using Trypsin/Lys-C, chymotrypsin, Glu-C, or Asp-N. (E) Sequence coverage maps of Fd′ and LC obtained following digestion with Trypsin/Lys-C, chymotrypsin, Glu-C, or Asp-N. The 4-protease union represents the combined sequence coverage obtained from all four protease digestions.

AnExSP has previously been reported as a rapid digestion method for bottom-up proteomics applications, typically employing digestion times ranging from 30 min to 4 h.^21^ Here, we investigated whether the digestion time could be further reduced for PEPPI-recovered antibody fractions without substantially affecting peptide detection performance. Recovered F(ab′)₂ fractions were subjected to AnExSP digestion using Trypsin/Lys-C and Lys-C for 1, 3, 10, and 30 min, followed by LC-MS analysis (**Fig. 4C**). The resulting base peak chromatographic profiles were highly similar across all digestion times, with no substantial differences observed in the major chromatographic signals. These results suggest that effective proteolysis can be achieved within as little as 1 min using the AnExSP workflow.

Next, the 3-min AnExSP digestion workflow was compared with a conventional SP3-based overnight digestion workflow using Trypsin/Lys-C, chymotrypsin, Glu-C, and Asp-N. The resulting digests were first examined by MALDI-TOF MS (**Fig. S3 and S4**) and then subjected to LC-MS analysis (**Fig. S5A**). For Trypsin/Lys-C digestion, which was analyzed in quadruplicate, the peak areas of all detected peptides were summed for each replicate and compared between AnExSP and SP3 (**Fig. S5B**). AnExSP consistently yielded higher total peptide peak areas than SP3 across all four replicates, with lower variability. Comparison of peptide identifications across all four protease conditions showed that each protease yielded peptides uniquely identified by AnExSP, with the number of AnExSP-specific peptides exceeding that of SP3-specific peptides in all cases (**Fig. 4D**). When sequence coverages obtained with all four proteases were combined, AnExSP achieved 95.4% coverage for Fd′, slightly higher than that obtained with SP3 (94.1%), while both methods achieved 100% coverage for LC (**Fig. 4E**).

These results indicate that the advantage of AnExSP in the PEPPI-AB workflow extends beyond the substantial reduction in digestion time. While reducing the digestion time to as little as 3 min, AnExSP maintained analytical reproducibility comparable to that of SP3 while providing robust peptide detection, more method-specific peptide identifications, and extensive sequence coverage. Its compatibility with multiple proteases further enables PEPPI-recovered fractions to be distributed among parallel digestion workflows with complementary cleavage specificities.

More broadly, the ability to direct physically isolated antibody species toward either middle-down or bottom-up MS characterization is an important feature of PEPPI-AB. Recovered fractions can be analyzed by middle-down or bottom-up MS approaches individually or divided between the two to obtain complementary information from the same antibody-derived species. This flexibility allows the analytical depth to be selected after fraction isolation, facilitating direct correspondence between species-level and peptide-level observations. Together with the previously reported ability of PEPPI-AnExSP to recover longer peptides,^21,22^ the use of complementary proteases may provide additional sequence information for antibody characterization and potentially support future de novo sequencing applications.

### 3.4 Applicability of PEPPI-AB to Different Antibody Subclasses and Enzymatically Processed Antibodies

To further evaluate the versatility of PEPPI-AB, the workflow was applied to an independent IgG1 reference antibody (NISTmAb) and human IgG subclasses (**Fig. 5A**). Application to NISTmAb yielded fractionation patterns comparable to those obtained for AIST-MAB. Intact IgG, HC, LC, F(ab′)₂, scFc, and Fd′ fractions were isolated using the same workflow, indicating that the hierarchical disassembly and recovery strategy was reproducible across independent IgG1 reference materials.

**Figure 5.**
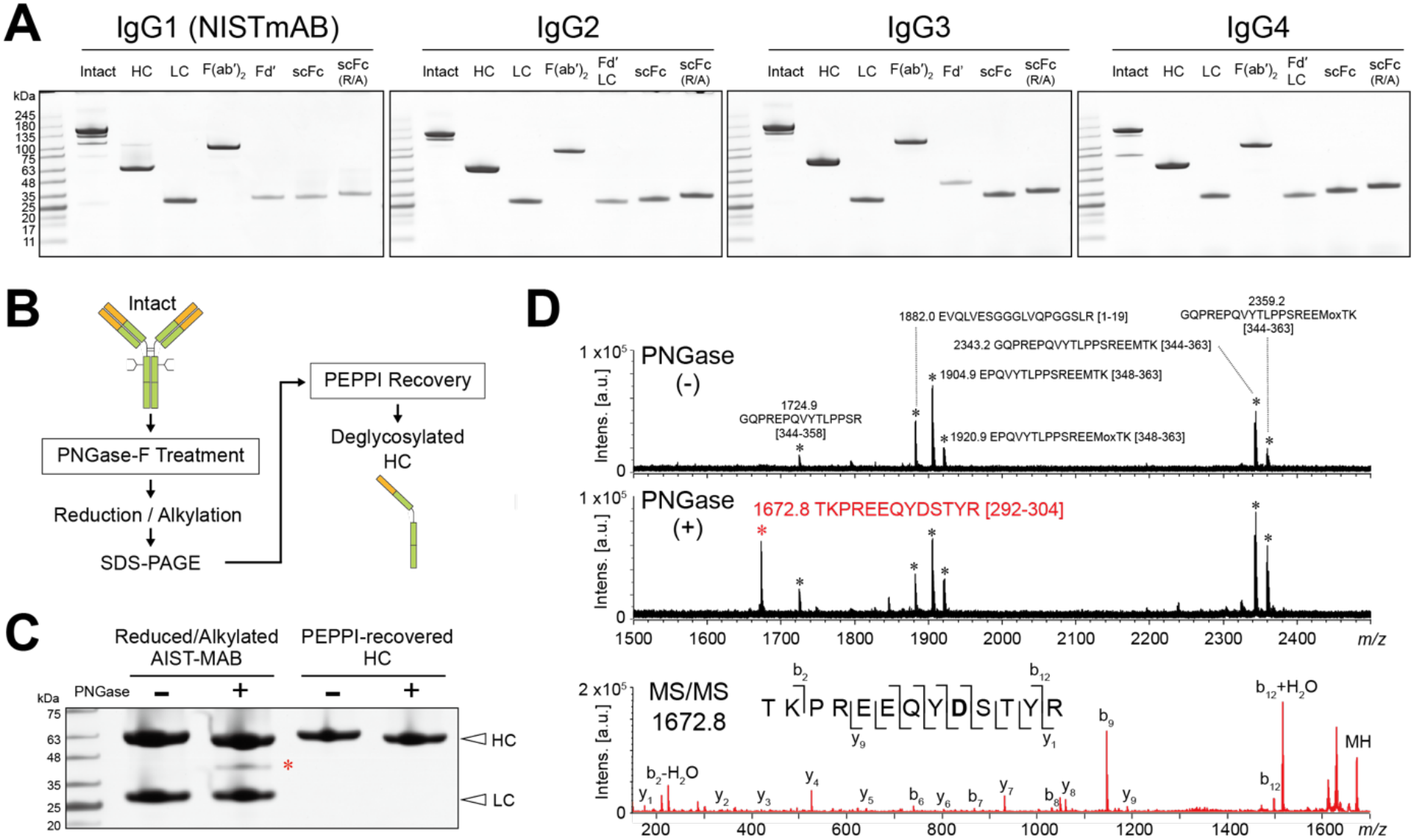
Application of PEPPI-AB to human IgG subclasses and PNGase F-treated antibodies. (A) Application of PEPPI-AB to human IgG subclasses. NISTmAb (IgG1) and recombinant human IgG2, IgG3, and IgG4 were subjected to the PEPPI-AB workflow, and the recovered fractions were analyzed by SDS-PAGE and visualized by CBB staining. Intact IgG, HC, LC, F(ab′)₂, scFc, and reduced/alkylated scFc [scFc (R/A)] were obtained for all four IgG subclasses. Fd′ was isolated as a distinct fraction from IgG1 and IgG3, whereas Fd′ and LC were not sufficiently resolved for IgG2 and IgG4 and were recovered together as an Fd′/LC fraction. (B) Schematic illustration of HC isolation from PNGase F-treated AIST-MAB. Following PNGase F-mediated deglycosylation, the antibody was reduced, alkylated, and separated by SDS-PAGE. The HC band was selectively recovered by PEPPI and subsequently subjected to peptide-level characterization. (C) PEPPI isolation of HC from PNGase F-treated IgG1. AIST-MAB was treated with (+) or without (−) PNGase F, followed by reduction and alkylation. The resulting samples and PEPPI-recovered HC fractions were analyzed by SDS-PAGE and visualized by CBB staining. * indicates PNGase F. (D) Peptide-level confirmation of PNGase F-mediated deglycosylation of PEPPI-recovered HC. Trypsin/Lys-C-digested peptides from HC recovered with or without PNGase F treatment were analyzed by MALDI-TOF MS. PNGase F treatment resulted in the appearance of a peptide ion at m/z 1672.8 corresponding to aa 292–304 (TKPREEQYDSTYR), in which Asp replaced Asn at the original N-glycosylation site. MALDI-MS/MS analysis of the m/z 1672.8 ion confirmed the peptide sequence based on the assigned b- and y-type fragment ions.

The applicability of PEPPI-AB was further examined using recombinant human IgG2, IgG3, and IgG4 antibodies. For all subclasses, intact IgG, HC, LC, F(ab′)₂, and scFc fractions were successfully isolated (**Fig. 5A**). However, subclass-dependent differences were observed during second-stage fractionation of F(ab′)₂. Fd′ and LC were resolved and recovered separately for IgG1 and IgG3, whereas co-migration occurred for IgG2 and IgG4 under the conditions used. Thus, PEPPI-AB enabled recovery of the major antibody-derived species across the human IgG subclasses examined, although isolation of Fd′ depended on its electrophoretic behavior. Because the separation of Fd′ from LC is influenced by sequence-dependent differences in apparent molecular mass and electrophoretic mobility, the suitability of current PAGE conditions should be evaluated for individual antibodies. Further optimization of electrophoretic conditions or incorporation of orthogonal separation methods may broaden the applicability of the workflow.

We next examined whether PEPPI-AB could be applied to antibodies that had undergone additional enzymatic processing. AIST-MAB was treated with PNGase F prior to electrophoretic fractionation (**Fig. 5B**). Following reduction and alkylation, SDS-PAGE revealed distinct HC and LC bands together with a clearly separated PNGase F band (**Fig. 5C**). The HC band was selectively excised and recovered by PEPPI while PNGase F remained in a different region of the gel. Subsequent MALDI-MS analysis of Trypsin/Lys-C-digests of the recovered HC identified a deglycosylated peptide corresponding to residues 292–304 (TKPREEQYDSTYR, *m/z* 1672.8), in which Asp replaced Asn at the original N-glycosylation site (**Fig. 5D**). MALDI-MS/MS analysis further confirmed the peptide sequence through assignment of b- and y-type fragment ions.

The successful recovery and characterization of PNGase F-treated HC demonstrate that PAGE fractionation can serve not only for structural disassembly but also for selective recovery of antibody-derived species from enzymatic reaction mixtures. In this case, the enzyme was electrophoretically separated from the target antibody-derived species before PEPPI recovery. This result suggests that the PEPPI-AB framework may be applicable to antibody-processing procedures beyond IdeS digestion and reductive cleavage, provided that the target products can be sufficiently resolved by PAGE.

## 4. Conclusions

In this study, we developed PEPPI-AB, a gel-based workflow for the hierarchical disassembly of antibodies into structurally defined antibody-derived species and their isolation and recovery for multi-level MS characterization. Iterative molecular processing, electrophoretic separation, and PEPPI recovery enabled these species to be physically isolated and subsequently directed toward complementary middle-down and bottom-up MS workflows. In this respect, PEPPI-AB extends high-resolution PAGE from a primarily analytical separation method to a preparative fractionation platform for antibody structural characterization. Unlike affinity- or chromatography-based approaches typically optimized for specific antibody species, PEPPI-AB provides a common fractionation framework that can be iteratively applied across multiple levels of antibody structural organization. Because the resulting species are recovered as isolated fractions, they can be allocated to complementary downstream analyses according to the analytical objective. The current workflow nevertheless has practical limitations. Isolation of specific species remains dependent on their electrophoretic resolution, and PAGE excision, PEPPI recovery, and sample purification are still largely manual processes. Further improvements in throughput will therefore depend primarily on reducing manual handling during the upstream fractionation workflow. Integration with automated sample handling and magnetic bead-based processing may provide a practical route toward parallel processing of multiple PAGE-recovered fractions. Overall, PEPPI-AB provides a flexible platform for antibody structural characterization, sequence analysis, and proteoform assessment. Its ability to physically isolate structurally defined antibody-derived species may further support applications in therapeutic antibody characterization and more complex antibody samples, including polyclonal and serum IgG.

## Author Contributions

A.T. and N.T. conceived the study and developed the PEPPI-AB workflow. P.T.K. and A.Th. contributed to the experimental design and led the intact-mass/middle-down MS analysis, including data acquisition and interpretation. A.T., T.K., K.S., N.S., K.M., Y.S., and N.T. contributed to the design and execution of the bottom-up MS experiments and to LC-MS/MS data acquisition, analysis, and interpretation. A.T. and N.T. wrote the original draft, and all authors contributed to the review and editing of the manuscript and approved the final version.

## Acknowledgments

This work was supported by JSPS KAKENHI 23K04963 and 26K01646 to N.T. The authors thank the German Research Foundation (*Deutsche Forschungsgemeinschaft*, DFG) for funding of the Eclipse mass spectrometer (INST 257-776-1 FUGG). The authors also thank Rimi Konishi (Ehime University) and Aya Nakayama (University of Tokyo) for technical assistance, and Erika Teraoka for English-language editing, manuscript review, and helpful discussions.

## Notes

The authors declare no competing financial interest.

