## Supplemental Data 1 for "PEPPI-AB: A Gel-Based Workflow for Hierarchical Disassembly and Multi-Level Mass Spectrometric Characterization of Antibodies"

* Corresponding author: takemori@m.ehime-u.ac.jp

### Supplementary Figures

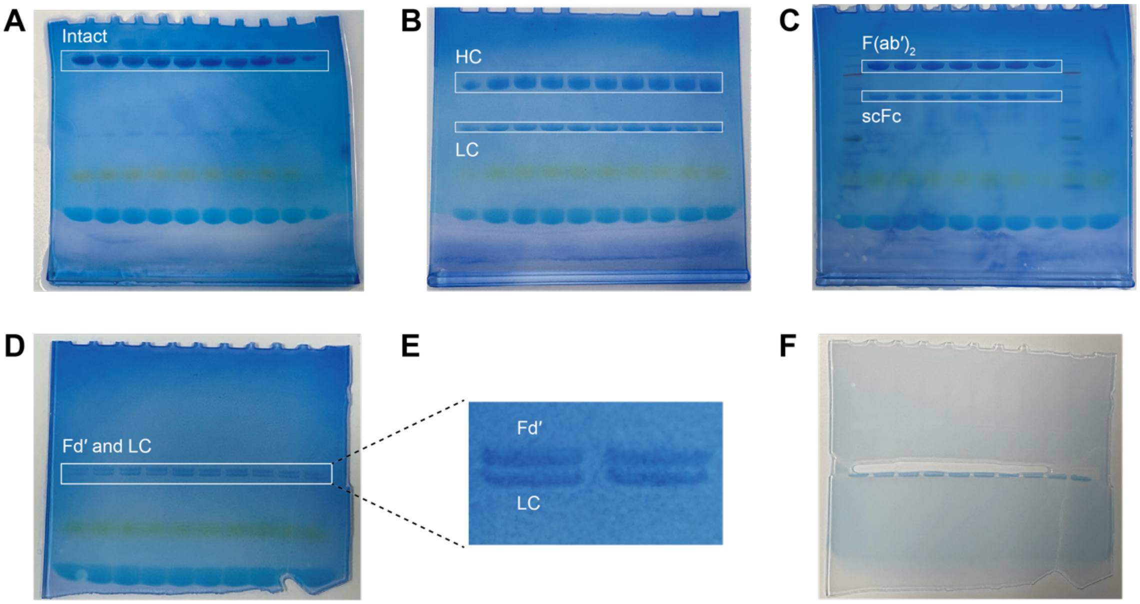


**Figure S1.** SDS-PAGE fractionation of antibody-derived species for PEPPI recovery.

Representative CBB-stained SDS-PAGE gels used for band-selective isolation of antibody-derived structural species in the PEPPI-AB workflow. (A) Intact IgG1 (AIST-MAB). (B) HC and LC generated by reduction and alkylation of intact IgG1. (C) F(ab′)$_2$ and scFc generated by IdeS digestion. White boxes in panels A–C indicate the gel regions excised for PEPPI recovery. (D) Fd′ and LC generated by reduction and alkylation of PEPPI-recovered F(ab′)$_2$. The boxed region is enlarged in panel E. (E) Enlarged view of the Fd′ and LC region in panel D, showing electrophoretic separation of the two fractions. (F) Gel after selective excision of the Fd′ bands from the gel shown in panel D. The gel was completely destained after excision to visualize the remaining LC bands, confirming selective excision of the Fd′ bands.

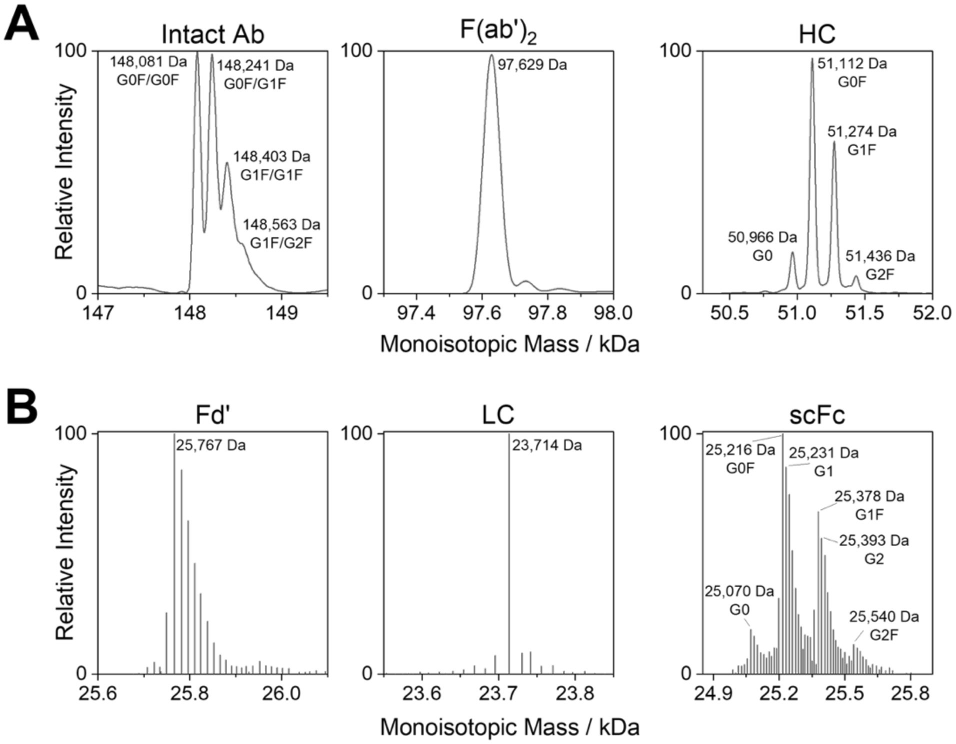


**Figure S2.** Deconvolved mass spectra from intact-mass and middle-down MS analyses.

(A) Medium-resolution (i.e., non-isotopically resolved) spectra deconvolved using UniDec. Labeled are the average masses and corresponding glycoform assignments. (B) High-resolution (i.e., isotopically resolved) spectra deconvolved using Xtract. Labeled are the monoisotopic masses and corresponding glycoform assignments.

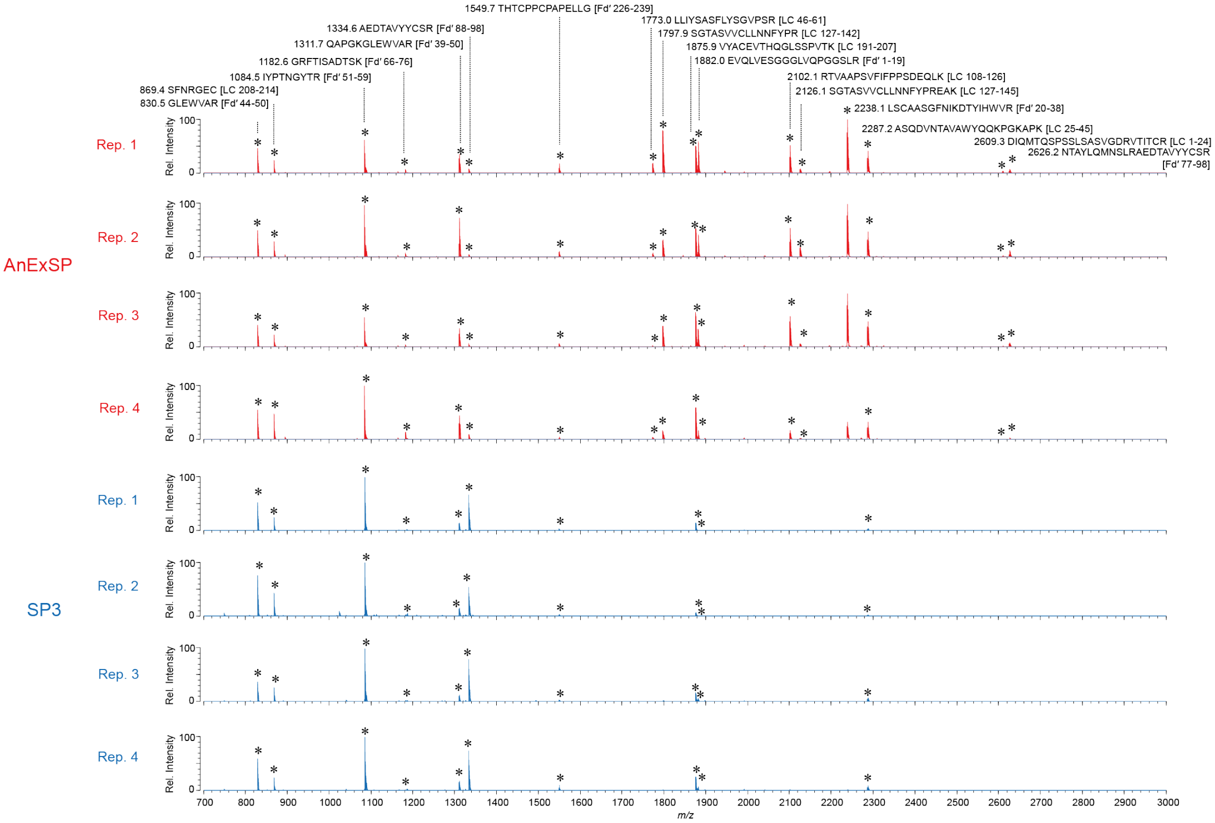


**Figure S3.** Peptide mass fingerprinting of Trypsin/Lys-C-digested $F(ab')_2$ by MALDI-TOF MS. PEPPI-recovered $F(ab')_2$ was digested with Trypsin/Lys-C using AnExSP for 3 min and compared with SP3-based overnight digestion (16 h). MALDI-TOF MS spectra from four independent replicates are shown for each sample-preparation method. Selected antibody-derived peptide ions are indicated by asterisks and annotated with their *m/z* values, peptide sequences, and residue positions.

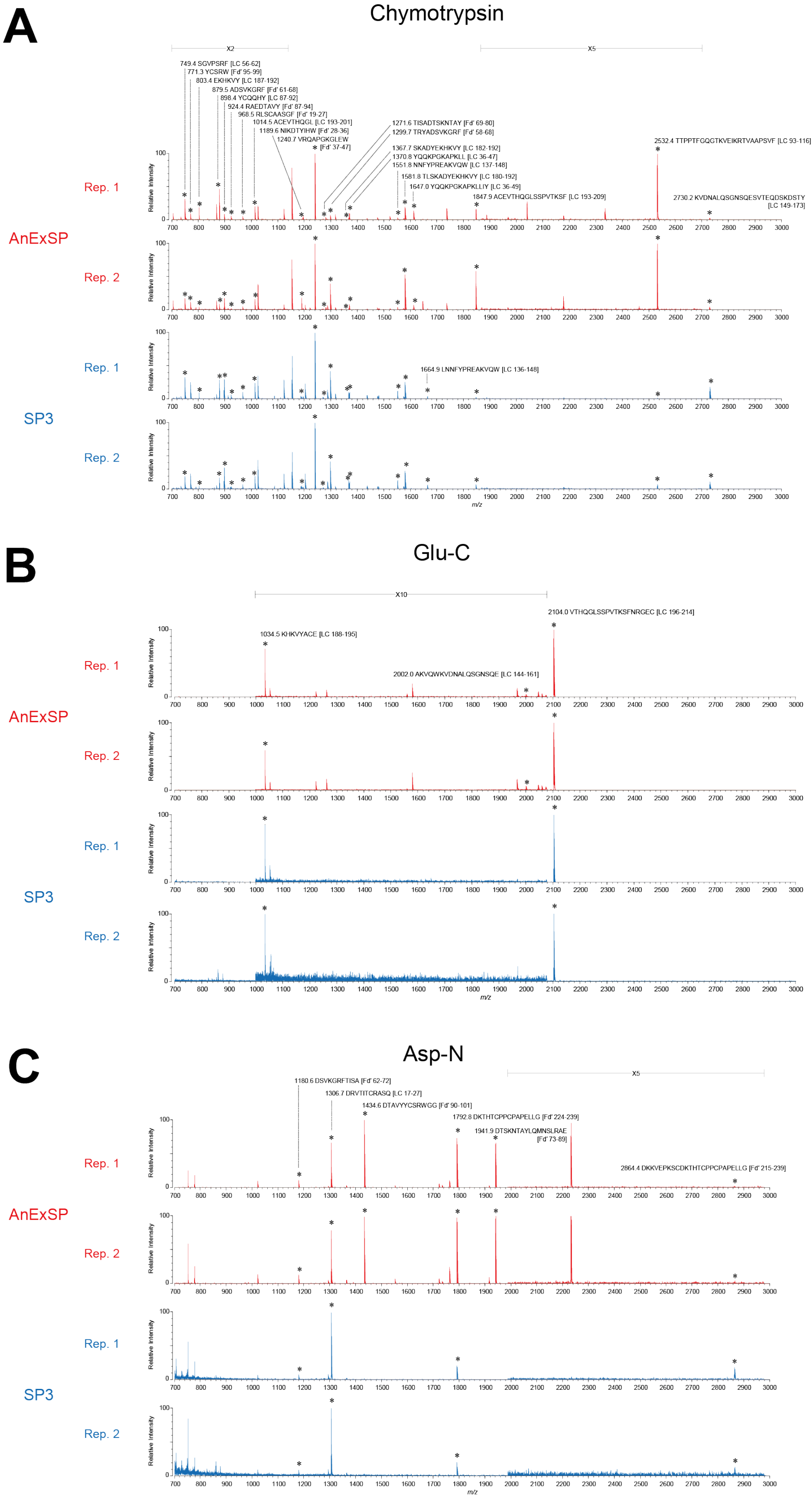

A
Chymotrypsin
X2
X5
749.4 SGVPSRF [LC 56-62]
771.3 YCSRW [Fd′ 95-99]
803.4 EKHKVY [LC 187-192]
879.5 ADSVKGRF [Fd′ 61-68]
898.4 YCQQHY [LC 87-92]
924.4 RAEDTAVY [Fd′ 87-94]
968.5 RLSCAASGF [Fd′ 19-27]
1014.5 ACEVTHQGL [LC 193-201]
1189.6 NIKDTYIHW [Fd′ 28-36]
1240.7 VRQAPGKGLEW [Fd′ 37-47]
1271.6 TISADTSKNTAY [Fd′ 69-80]
1299.7 TRYADSVKGRF [Fd′ 58-68]
1367.7 SKADYEKHKVY [LC 182-192]
1370.8 YQQKPGKAPKLL [LC 36-47]
1551.8 NNFYPREAKVQW [LC 137-148]
1581.8 TLSKADYEKHKVY [LC 180-192]
1647.0 YQQKPGKAPKLLIY [LC 36-49]
1847.9 ACEVTHQGLSSPVTKSF [LC 193-209]
2532.4 TTPPTFGQGTKVEIKRTVAAPSVF [LC 93-116]
2730.2 KVDNALQSGNSQESVTEQDSKDSTY [LC 149-173]
AnExSP
Rep. 1
Relative Intensity
100
0
700 800 900 1000 1100 1200 1300 1400 1500 1600 1700 1800 1900 2000 2100 2200 2300 2400 2500 2600 2700 2800 2900 3000
Rep. 2
Relative Intensity
100
0
700 800 900 1000 1100 1200 1300 1400 1500 1600 1700 1800 1900 2000 2100 2200 2300 2400 2500 2600 2700 2800 2900 3000
SP3
Rep. 1
1664.9 LNNFYPREAKVQW [LC 136-148]
Relative Intensity
100
0
700 800 900 1000 1100 1200 1300 1400 1500 1600 1700 1800 1900 2000 2100 2200 2300 2400 2500 2600 2700 2800 2900 3000
Rep. 2
Relative Intensity
100
0
700 800 900 1000 1100 1200 1300 1400 1500 1600 1700 1800 1900 2000 2100 2200 2300 2400 2500 2600 2700 2800 2900 3000
m/z
B
Glu-C
X10
1034.5 KHKVYACE [LC 188-195]
2002.0 AKVQWKVDNALQSGNSQE [LC 144-161]
2104.0 VTHQGLSSPVTKSFNRGEC [LC 196-214]
AnExSP
Rep. 1
Relative Intensity
100
0
700 800 900 1000 1100 1200 1300 1400 1500 1600 1700 1800 1900 2000 2100 2200 2300 2400 2500 2600 2700 2800 2900 3000
Rep. 2
Relative Intensity
100
0
700 800 900 1000 1100 1200 1300 1400 1500 1600 1700 1800 1900 2000 2100 2200 2300 2400 2500 2600 2700 2800 2900 3000
SP3
Rep. 1
Relative Intensity
100
0
700 800 900 1000 1100 1200 1300 1400 1500 1600 1700 1800 1900 2000 2100 2200 2300 2400 2500 2600 2700 2800 2900 3000
Rep. 2
Relative Intensity
100
0
700 800 900 1000 1100 1200 1300 1400 1500 1600 1700 1800 1900 2000 2100 2200 2300 2400 2500 2600 2700 2800 2900 3000
m/z
C
Asp-N
X5
1180.6 DSVKGRFTISA [Fd′ 62-72]
1306.7 DRVTITCRASQ [LC 17-27]
1434.6 DTAVYYCSRWGG [Fd′ 90-101]
1792.8 DKTHTCPPCPAPELLG [Fd′ 224-239]
1941.9 DTSKNTAYLQMNSLRAE [Fd′ 73-89]
2864.4 DKKVEPKSCDKTHTCPPCPAPELLG [Fd′ 215-239]
AnExSP
Rep. 1
Relative Intensity
100
0
700 800 900 1000 1100 1200 1300 1400 1500 1600 1700 1800 1900 2000 2100 2200 2300 2400 2500 2600 2700 2800 2900 3000
Rep. 2
Relative Intensity
100
0
700 800 900 1000 1100 1200 1300 1400 1500 1600 1700 1800 1900 2000 2100 2200 2300 2400 2500 2600 2700 2800 2900 3000
SP3
Rep. 1
Relative Intensity
100
0
700 800 900 1000 1100 1200 1300 1400 1500 1600 1700 1800 1900 2000 2100 2200 2300 2400 2500 2600 2700 2800 2900 3000
Rep. 2
Relative Intensity
100
0
700 800 900 1000 1100 1200 1300 1400 1500 1600 1700 1800 1900 2000 2100 2200 2300 2400 2500 2600 2700 2800 2900 3000
m/z

**Figure S4.** Peptide mass fingerprinting of PEPPI-recovered $F(ab')_2$ digested with complementary proteases by MALDI-TOF MS.

(A–C) MALDI-TOF MS peptide mass fingerprints obtained from PEPPI-recovered $F(ab')_2$ following digestion with (A) chymotrypsin, (B) Glu-C, and (C) Asp-N. For each protease, AnExSP digestion (3 min) was compared with SP3-based overnight digestion (16 h). Spectra from two independent replicates are shown for each sample-preparation method. Selected antibody-derived peptide ions are indicated by asterisks and annotated with their *m/z* values, peptide sequences, and residue positions.

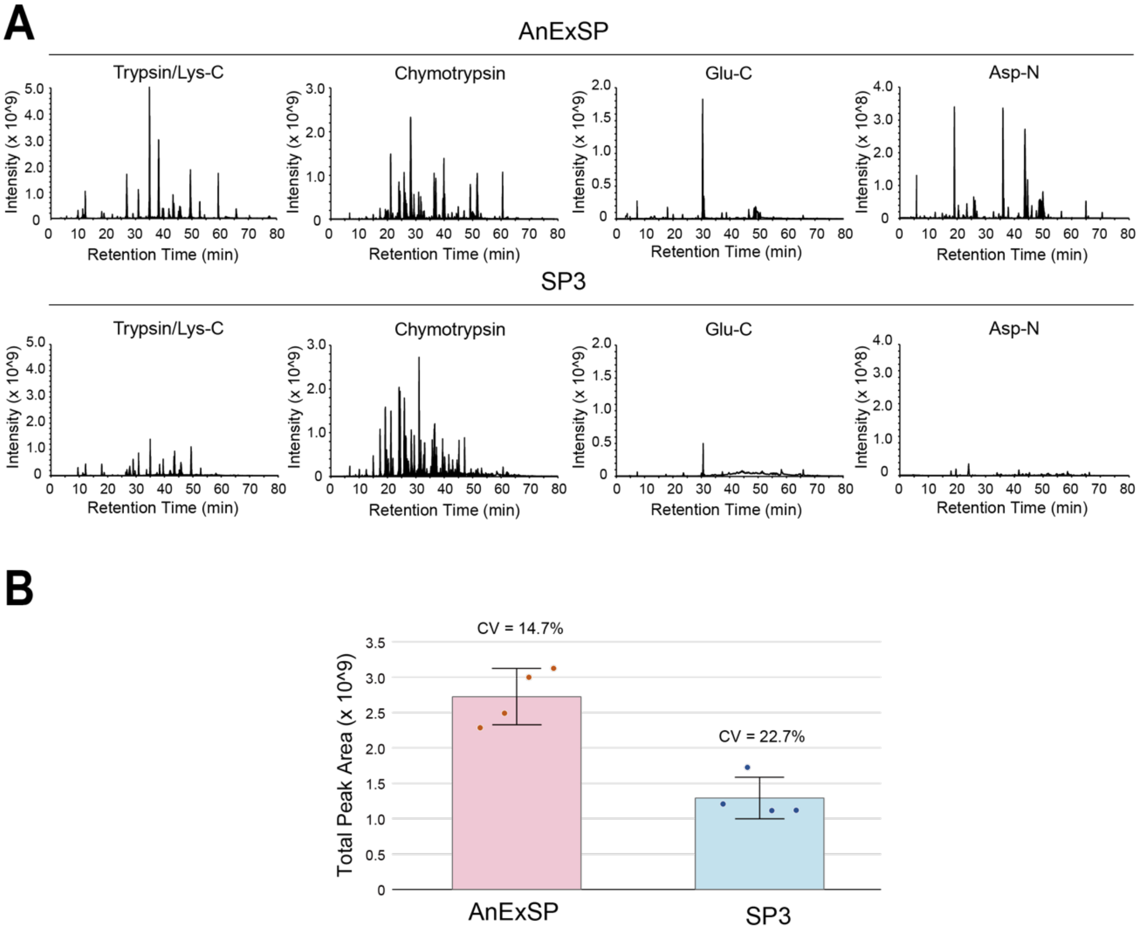



**Figure S5.** Bottom-up MS characterization of PEPPI-recovered $F(ab')_2$ using AnExSP.

(A) Total ion chromatograms (TICs) of $F(ab')_2$ digests prepared by 3-min AnExSP digestion or SP3-based overnight digestion (16 h) using Trypsin/Lys-C, chymotrypsin, Asp-N, and Glu-C. (B) Comparison of total peptide peak areas between 3-min AnExSP digestion and SP3-based overnight digestion with Trypsin/Lys-C. The peak areas of all peptides detected in each replicate were summed and compared between the two workflows (n = 4).

### Supplementary Tables

**Table S1**. Deconvolved masses obtained from direct-infusion MS analysis of intact IgG and antibody-derived species. $^{+}$Average mass (non-isotopically resolved spectra, analyzed with UniDec), $^{*}$monoisotopic mass (isotopically resolved spectra, analyzed with Xtract), $^{x}$Incomplete reduction/alkylation (one disulfide bond remaining).

| Species | Proteoforms | Theo. Mass / Da | Exp. Mass / Da | ΔMass / ppm |
| --- | --- | --- | --- | --- |
| $F(ab')_2^{+}$ | | 97,628.0 | 97,628.5 | 5.1 |
| $LC^{*}$ | | 23,713.63 | 23,713.6 | -1.3 |
| $Fd'^{*}$ | | 25,766.67 | 25,766.6 | -2.7 |
| $scFc^{*}$ | Man5 | 24988.3 | 24988.2 | -8.0 |
| | G0F-GlcNAc | 25013.4 | 25014.3 | 36.0 |
| | G0 | 25,070.4 | 25,070.3 | -4.0 |
| | G1F-GlcNAc | 25175.4 | 25176.3 | 35.7 |
| | G0F | 25,216.4 | 25,216.3 | -4.0 |
| | G1 | 25,232.4 | 25,232.3 | -4.0 |
| | G1F | 25,378.5 | 25,378.4 | -3.9 |
| | G2 | 25,394.5 | 25,393.3 | -47.3 |
| | G2F | 25,540.5 | 25,540.4 | -3.9 |
| $HC^{+,x}$ | G0 | 50,966.7 | 50,965.8 | -17.7 |
| | G0F | 51,112.8 | 51,112.3 | -9.8 |
| | G1F | 51,274.9 | 51,274.3 | -11.7 |
| | G2F | 51,436.9 | 51,435.7 | -23.3 |
| Intact $IgG^{+}$ | G0F/G0F | 148,056 | 148,081 | 168.9 |
| | G0F/G1F | 148,218 | 148,241 | 155.2 |
| | G1F/G1F | 148,380 | 148,403 | 155.0 |
| | G1F/G2F | 148,542 | 148,563 | 141.4 |

**Table S2.** Peptide identification results obtained by PEAKS for AnExSP digestion with Trypsin/Lys-C, chymotrypsin, Glu-C, and Asp-N (separate Excel file).

**Table S3.** Peptide identification results obtained by PEAKS for SP3 digestion with Trypsin/Lys-C, chymotrypsin, Glu-C, and Asp-N (separate Excel file).
